# Long-term osimertinib treatment gives rise to a heterogeneous ΔNp63-high state in lung adenocarcinoma

**DOI:** 10.64898/2026.11.29.770028

**Authors:** Sharan Srinivasan, James V. Alvarez

**Author notes:** Corresponding Author: James V. Alvarez, Fred Hutchinson Cancer Center, 1100 Fairview Ave N, M5-C803, Seattle WA 98109. The authors declare no conflicts.

## Abstract

Nearly all patients with *EGFR*-mutant lung adenocarcinoma treated with osimertinib eventually develop resistance. Alongside genetic mechanisms that restore pathway signaling, a subset of tumors acquires resistance through a change in cellular identity, including transdifferentiation from adenocarcinoma to squamous cell carcinoma. Because transformed tumors are generally sampled only at progression and profiled in bulk, the cellular composition of these populations and the course by which they arise during treatment remain poorly defined. Here we derived four independent osimertinib-resistant lines by maintaining PC9 cells in 500 nM osimertinib for 120 days. Whole-exome sequencing revealed convergent acquisition of genomic alterations at RAS–MAPK pathway loci, with copy number gains at *RAF1* and activating *KRAS* or *NRAS* mutations in all four lines. Despite this genomic convergence, the lines occupied distinct transcriptional states, including a mesenchymal state, a parental-like state, and a ΔNp63-high basal-like state. Immunohistochemistry and single-cell RNA sequencing demonstrated that ΔNp63 expression was restricted to a minority subpopulation within the ΔNp63-high lines, which exhibited a distinct basal transcriptional program. Withdrawal of osimertinib reduced ΔNp63 expression, indicating that continued drug exposure contributes to maintenance of this state. Proteomic profiling of the acute drug response identified transient induction of *SOX2*, and *SOX2* loss altered the transcriptional response to sustained *EGFR* inhibition. These findings indicate that osimertinib-resistant populations remain heterogeneous in cell state, and that transformation-associated states can be confined to a subpopulation of resistant cells.

## Introduction

Activating mutations in EGFR define a molecularly distinct subset of non-small cell lung cancers that is responsive to targeted inhibition of EGFR signaling. EGFR tyrosine kinase inhibitors (TKIs) have substantially improved clinical outcomes for patients with EGFR-mutant lung adenocarcinoma, with the third-generation inhibitor osimertinib established as first-line therapy for this population due to its activity against the T790M gatekeeper mutation^1^. However, nearly all patients eventually develop resistance to osimertinib, limiting treatment options for these patients.

The most common resistance mechanisms found in this setting comprise genetic mutations such as EGFR C797S that inhibit drug binding, amplification or mutation of alternate receptor tyrosine kinases such as *MET* or *HER2*, or activating mutations in downstream signaling proteins that restore RAS-MAPK signaling despite continued EGFR inhibition^1^. A substantial fraction of resistant tumors, however, lack an identifiable genetic resistance mechanism^1^. These tumors have often undergone transcriptional or epigenetic adaptations that alter their dependence on EGFR signaling, such as epithelial-to-mesenchymal transition (EMT), as well as histological transformation from adenocarcinoma to small-cell lung cancer (SCLC) or squamous cell carcinoma (SCC). In particular, squamous transdifferentiation occurs in up to 9% of patients with EGFR-mutant lung adenocarcinoma progressing on first-line osimertinib and is associated with poor prognosis^2^.

Comparatively little is known about adenocarcinoma to squamous transformation. Paired genomic analyses of matched pre- and post-transformation specimens demonstrate that the two histologic components share a common clonal origin and are not distinguished by recurrent genomic alterations, suggesting that transformation proceeds without a distinct mutational driver^2^. Rather, comprehensive profiling of mixed-histology and pre- and post-transformation tumors has shown that transformation is driven primarily by transcriptional reprogramming, and is accompanied by upregulation of PI3K/AKT, MYC, and PRC2 pathway genes; additionally, studies have shown that concurrent activation of PI3K/AKT and MYC is sufficient to induce squamous features in *EGFR*-mutant preclinical models^2^. Squamous identity itself is specified by lineage transcription factors, principally ΔNp63 and SOX2, which cooperate to impose squamous transcriptional and metabolic programs^3^. Although these pathways are associated with squamous identity, the cellular context in which transformation occurs during prolonged drug treatment remains poorly defined.

The cellular adaptations that follow acute EGFR inhibitor therapy are also likely to influence squamous transformation. Drug-tolerant persister cells (DTPs), which survive initial treatment, are transcriptionally heterogeneous and can transition between distinct cell states and engage adaptive signaling and transcriptional programs that are not active prior to treatment^4–7^. In addition, therapy resistance can also develop from initially drug-sensitive DTPs rather than purely through the selection of pre-existing resistant clones, and the path that a tumor cell takes to resistance influences the biology of the resulting resistant cells^8^. Understanding the relationship between these early adaptations and the cellular states observed following prolonged drug exposure is therefore important for identifying the processes that contribute to acquired resistance.

In the current study, we examine the genetic and transcriptional changes that accompany the development of osimertinib resistance in EGFR-mutant lung cancer. We derived four independent osimertinib-resistant lines from a common parental population and find that osimertinib resistance in these lines converges on RAS–MAPK pathway activation while adopting divergent transcriptional states, including a ΔNp63-high squamous-like state that is restricted to a minority of cells. We further find that SOX2 is transiently induced during the acute response to EGFR inhibition and shapes the transcriptional response of drug-tolerant persister cells. These findings describe parallel genetic and cell state trajectories during the evolution of EGFR inhibitor resistance.

## Results

### Long-term osimertinib treatment gives rise to drug-tolerant persister cells with unique genomic characteristics

To study how resistant states emerge and persist during prolonged EGFR inhibitor therapy, we passaged four independent replicates of PC9 cells stably transduced with a lentiviral vector encoding Cas9, RFP, and a non-targeting sgRNA (hereafter PC9-NT), in 500 nM osimertinib for 120 days, yielding osimertinib-resistant lines designated OR-A through OR-D (Fig 1A). All four lines exhibited an initial decline in cell number over the first 15-30 days before resuming exponential growth under continuous drug treatment. To verify that resistance was stable in the absence of drug, we withdrew osimertinib for 1 week before challenging the lines with drug and quantified cell viability via CellTiter-Glo. All four drug-resistant lines exhibited reduced osimertinib sensitivity relative to parental PC9 cells (Fig 1B).

**Figure 1:**
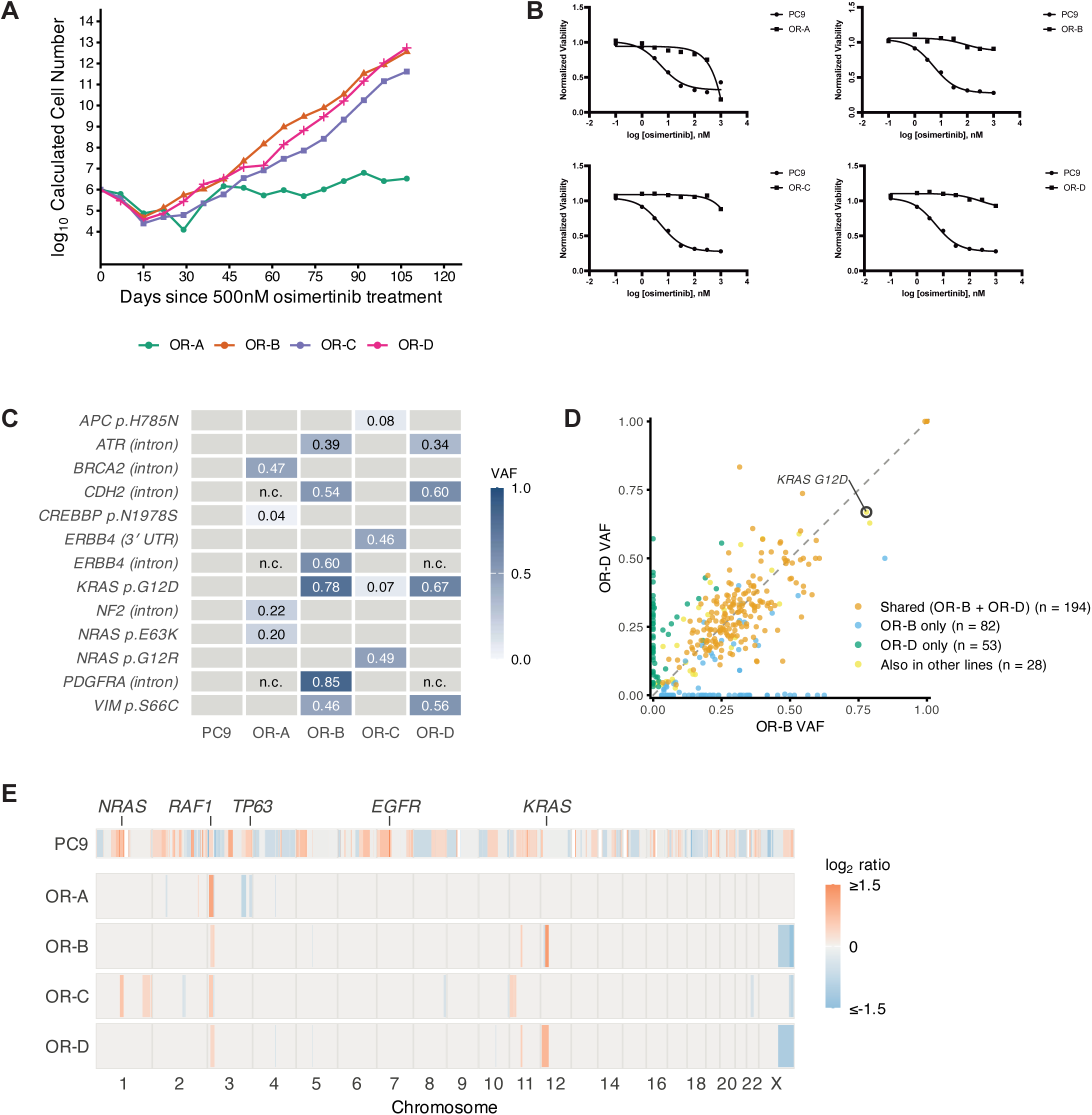
Long-term osimertinib treatment gives rise to drug-resistant populations with distinct and shared genomic alterations. **(A)** Growth of four independent PC9 cultures (OR-A to OR-D) under continuous 500 nM osimertinib, shown as log_10_-transformed cumulative cell number. **(B)** Osimertinib dose-response of each OR line compared with parental PC9, measured by CellTiter-Glo after 72 h. Viability is normalized to vehicle; mean of 4 biological replicates. **(C)** Variant allele frequency (VAF) of somatic variants in known cancer-associated genes, from whole-exome sequencing. Only variants detected in at least one line are shown (≥5 alt reads). Gray, not detected; n.c., not covered (<10 reads). **(D)** VAFs of single-nucleotide variants in OR-B and OR-D, colored by which lines carry them. Dashed line, y = x. **(E)** Genome-wide copy number (CNVkit log2 ratio). Top: parental PC9 relative to a flat copy-neutral reference. Bottom: OR-A to OR-D relative to parental PC9. Selected genes are marked.

To identify genetic alterations associated with prolonged osimertinib exposure, we performed whole-exome sequencing (WES) on all four resistant lines and the parental population. Focusing on variants in known oncogenes, we found that OR-B and OR-D both carried a KRAS p.G12D (c.35G>A) activating mutation, with variant allelic frequencies (VAF) of 0.77 and 0.67, respectively. Most other variants we recovered were likewise shared between these two lines, including intronic variants in CDH2 and ATR and the missense variant VIM p.S66C (Fig 1C). We also found an NRAS p.G12R activating mutation and a 3’UTR mutation in ERBB4 in the OR-C cells (VAFs of 0.49 and 0.46, respectively), as well as an NRAS p.E63K mutation (VAF = 0.20) in the OR-A cells (Fig 1C). Copy number analysis showed that all four resistant lines acquired amplifications at the RAF1 locus. Additionally, OR-B and OR-D cells also amplified the KRAS locus, and OR-C acquired copy number gains at the NRAS locus (Fig 1E). The fact that four independently passaged replicates all exhibited copy number gains at the RAF1 locus while also acquiring unique RAS pathway mutations points to strong and repeated selection of RAS/MAPK signaling under sustained EGFR inhibition.

Given the shared oncogenic variants between OR-B and OR-D cells, we expanded our analysis to compare all sequence variants recovered from the two lines. Out of the variants detected in either OR-B or OR-D cells, we found that 194 were shared across both cell lines, and the allelic frequencies of these variants were highly correlated (Pearson r = 0.80, P < 2.2×10^-16^), whereas 82 were private to OR-B and 53 to OR-D cells (Fig 1D). This correlation indicates that the shared variants are present at similar frequencies in both lines, consistent with their inheritance from a common ancestral subclone rather than independent acquisition during osimertinib resistance.

### Osimertinib-resistant cells adopt distinct transcriptional states, including a ΔNp63-high basal-like state

To characterize the transcriptional features of the osimertinib-resistant lines, we performed bulk RNA-sequencing on all resistant lines, as well as parental PC9 cells and PC9-NT cells. Principal component analysis (PCA) revealed three distinct transcriptional profiles among the resistant lines (Fig 2A). OR-C clustered closely with parental PC9 cells, whereas OR-A separated primarily along PC2, which accounted for 38% of the variance. Genes contributing most to this separation included several associated with epithelial-to-mesenchymal transition (EMT), including VIM, SNAI2, FN1, COL5A1, and L1CAM, all of which were strongly upregulated in OR-A (Fig 2B). In contrast, OR-B and OR-D clustered closely together and separated from the other lines along PC1, which accounted for 41% of the variance. Genes contributing most to this separation included MMP10, ALDH1A1, CLEC2B, and TP63 (Fig 2A, B). Together, these results reveal substantial transcriptional heterogeneity among independently derived osimertinib-resistant lines, with OR-B and OR-D exhibiting highly similar expression profiles.

**Figure 2:**
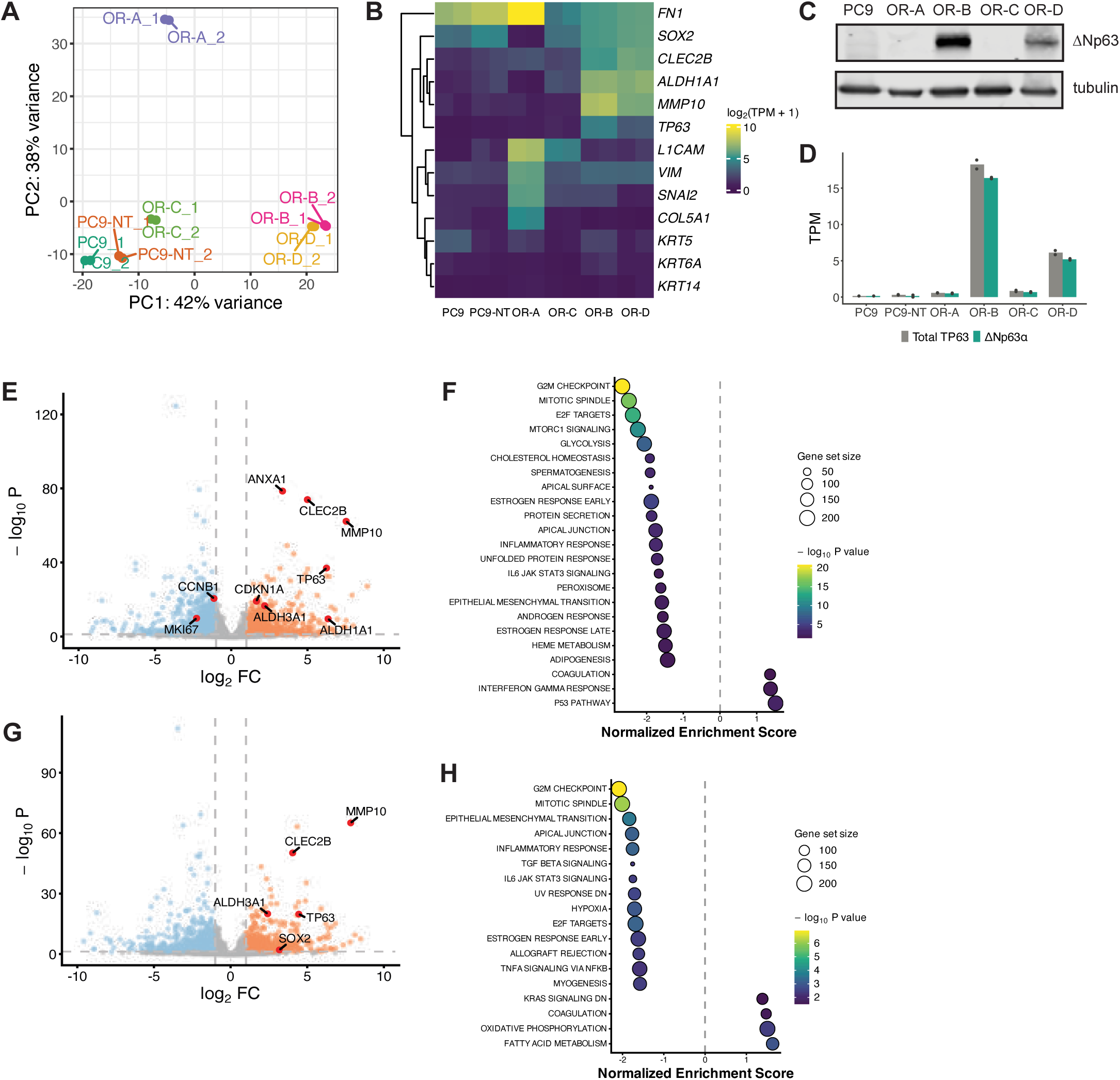
Osimertinib-resistant cells adopt distinct transcriptional states, including a ΔNp63-high, basal-like state. **(A)** Principal component analysis of bulk RNA-seq from parental PC9, PC9-NT (empty-vector control), and OR-A to OR-D (n = 2 per line). **(B)** Expression of selected lineage, EMT and basal/squamous markers, shown as log_2_(TPM + 1). Genes are ordered by hierarchical clustering. **(C)** Western blot of ΔNp63, with tubulin as loading control. **(D)** Expression of total TP63 transcripts and the ΔNp63α isoform, expressed as transcripts per million (TPM). **(E, G)** Differential expression comparing OR-B and OR-D with parental PC9 (E) or with OR-A and OR-C (G), using DESeq2. Dashed lines indicate |log_2_FC| = 1 and Benjamini-Hochberg (BH) adjusted P = 0.05. Selected genes are labeled. **(F, H)** Gene set enrichment analysis (MSigDB Hallmark) of the comparisons in E and G, respectively. Only gene sets with BH-adjusted P < 0.05 are shown. Dot size indicates gene set size; color indicates -log_10_ BH-adjusted P.

TP63 encodes a lineage transcription factor that regulates basal and squamous epithelial identity. Its N-terminally truncated isoform, ΔNp63, is the predominant isoform driving squamous carcinomas. Because TP63 was among the genes driving PC1, we measured ΔNp63 protein by Western blot using an isoform-specific antibody. ΔNp63 was highly expressed in OR-B and OR-D cells and undetectable in parental PC9, OR-A and OR-C cells (Fig 2C). Consistent with this finding, nearly all TP63 reads in OR-B and OR-D mapped to the ΔNp63α transcript (ENST00000354600), with no detectable TAp63 expression (Fig 2D). Squamous identity is specified by ΔNp63 acting in concert with SOX2³, and we therefore examined SOX2 expression across the resistant lines. SOX2 was elevated in OR-B and OR-D relative to parental PC9 and PC9-NT cells, whereas OR-A had lost SOX2 expression entirely (Fig 2B). Among the resistant lines, elevated SOX2 expression was thus confined to the two that expressed ΔNp63.

To characterize the transcriptional program associated with elevated ΔNp63 expression, we used DESeq2 to perform differential gene expression analysis comparing OR-B and OR-D cells with parental PC9 and PC9-EV cells. We identified 1,073 upregulated and 1,114 downregulated genes (FDR-adjusted P < 0.05, |log_2_FC| > 1; Fig 2E) in OR-B and OR-D cells. Upregulated genes included TP63, CLEC2B, MMP10, and ANXA1, and the aldehyde dehydrogenases ALDH1A1 and ALDH3A1. Gene set enrichment analysis using the MSigDB Hallmark collection revealed reduced expression of genes associated with cell proliferation, including G2M checkpoint (NES = -2.66), mitotic spindle (NES = -2.48), and E2F targets (NES = -2.38). mTORC1 signaling (NES = -2.24) and glycolysis (NES = -2.48) were also negatively enriched (Fig 2F), consistent with reduced MKI67 and CCNB1 expression and increased CDKN1A expression in these lines (Fig 2E). In contrast, the p53 pathway (NES = 1.52), interferon-gamma response, and coagulation were positively enriched in OR-B and OR-D. Because the resistant lines were maintained in 500 nM osimertinib while parental cells were cultured without drug, some of these transcriptional differences may reflect ongoing drug pressure rather than stable features of the resistant state.

Finally, to identify transcriptional features that distinguish the ΔNp63-high lines from other osimertinib-resistant cells, we compared OR-B and OR-D directly with OR-A and OR-C (Fig 2G). TP63, MMP10, CLEC2B, and ALDH3A1 remained among the most strongly upregulated genes, while gene sets associated with cell proliferation were again negatively enriched (Fig 2H). These findings indicate that reduced expression of proliferation-associated genes is a distinguishing feature of the ΔNp63-high lines rather than a general characteristic of acquired osimertinib resistance. Together, these analyses reveal distinct transcriptional profiles among independently derived osimertinib-resistant lines, including a shared ΔNp63-high, SOX2-high program in OR-B and OR-D cells characterized by elevated expression of basal-associated genes and reduced expression of proliferation-associated genes.

### Basal-like resistant cells comprise distinct ΔNp63-high and ΔNp63-low subpopulations

Bulk RNA-sequencing revealed elevated TP63 expression in OR-B and OR-D cells but could not determine whether this expression was uniform across the populations or restricted to a subset of cells. To distinguish between these possibilities, we performed immunohistochemistry (IHC) for ΔNp63 on formalin-fixed cell blocks of parental PC9, OR-B and OR-D cells. Whereas parental PC9 cells were negative for ΔNp63, 19.4% of OR-B cells and 10.1% of OR-D cells were ΔNp63-positive (Fig 3A; Kruskal-Wallis P = 0.003). Thus, despite elevated TP63 expression in bulk RNA-seq, ΔNp63 protein expression was restricted to a minority of cells within each resistant line.

**Figure 3:**
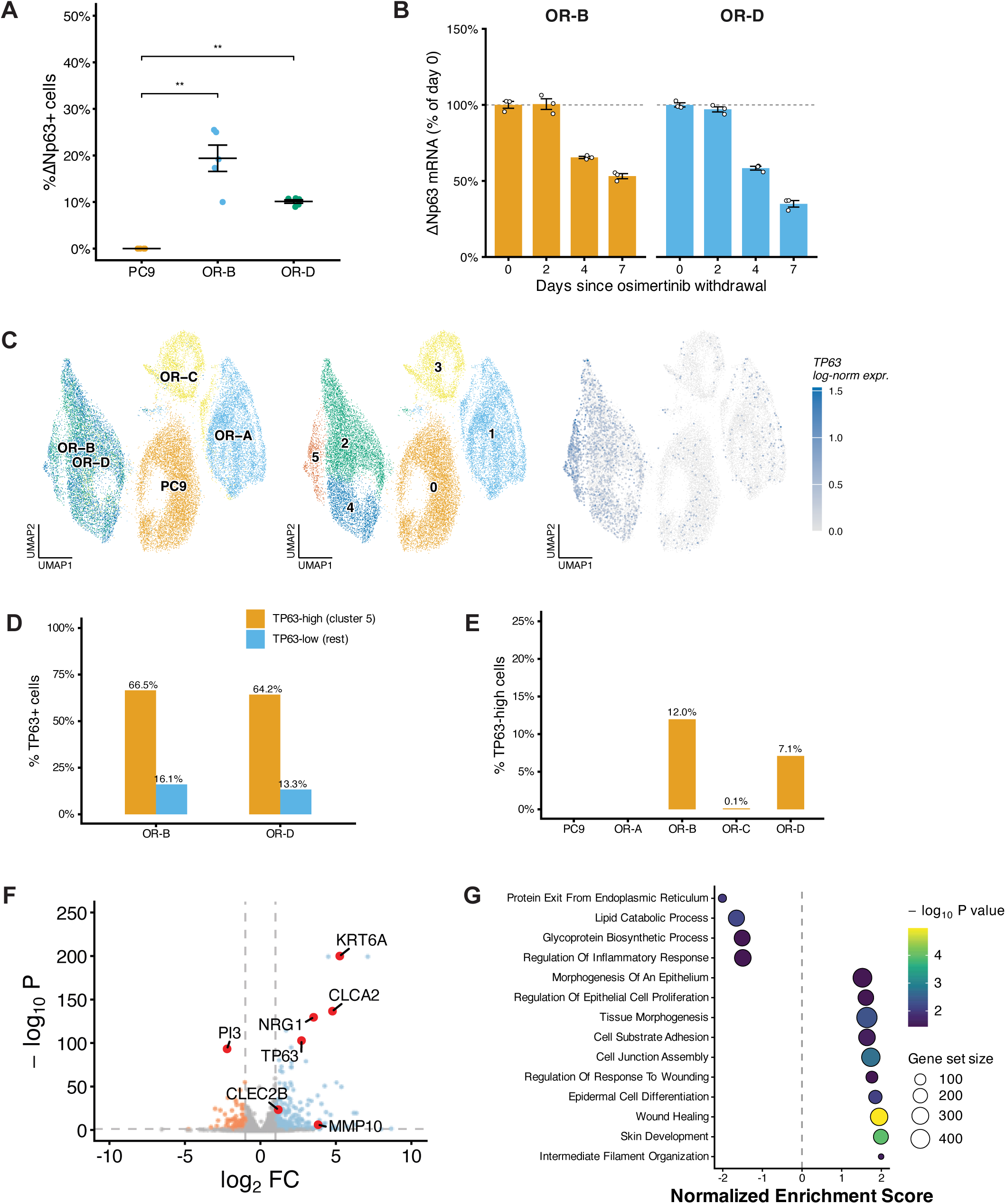
Basal-like resistant cells comprise distinct ΔNp63-high and ΔNp63-low subpopulations. **(A)** Percentage of ΔNp63-positive nuclei determined by immunohistochemistry. Individual points represent fields of view; bars, mean ± SEM. **, P < 0.01, Kruskal-Wallis P. **(B)** ΔNp63 mRNA expression following osimertinib withdrawal, measured by RT-qPCR and expressed relative to day 0. Points represent 3 technical replicates; bars, mean ± SD. **(C)** UMAP visualization of single-cell RNA-seq data from parental PC9 and OR-A to OR-D cells, colored by cell line (left), Leiden cluster (middle), and TP63 expression (right; log-transformed counts per 10,000 transcripts). **(D)** Percentage of cells with at least one detected TP63 transcript in cluster 5 (TP63-high) and the remaining cells. **(E)** Percentage of cells from each cell line assigned to the TP63-high cluster. **(F)** Pseudobulk differential gene expression analysis comparing cells in the TP63-high cluster with the remaining cells within OR-B and OR-D using DESeq2. Dashed lines indicate |log_2_FC| = 1 and B-H adjusted P = 0.05. **(G)** Selected GO Biological Process gene sets enriched in the comparison in F. Dot size indicates gene set size; color indicates -log_10_ BH-adjusted P.

We next asked whether ΔNp63 expression was maintained in the absence of osimertinib. OR-B and OR-D cells were withdrawn from osimertinib, and ΔNp63 transcript levels were measured by qPCR over seven days. Expression remained stable for the first two days before declining to 53% and 35% of baseline levels in OR-B and OR-D cells, respectively, by day seven (Fig 3B). These findings suggest that continued osimertinib exposure contributes to the maintenance of elevated ΔNp63 expression in these resistant lines. However, whether ΔNp63-positive and ΔNp63-negative cells represent transcriptionally distinct subpopulations remained unclear.

To characterize transcriptional heterogeneity within the resistant lines, we performed single-cell RNA sequencing (scRNA-seq) of parental PC9 cells and all four osimertinib-resistant lines. Uniform manifold approximation and projection (UMAP) revealed four major groups corresponding to parental PC9, OR-A, OR-C, and the closely overlapping OR-B and OR-D populations (Fig 3C). Parental PC9 and OR-A cells each mapped predominantly to a single cluster (98.5% and 99.2%, respectively), as did most OR-C cells (71.5%). In contrast, OR-B and OR-D cells were distributed across several shared subclusters (Fig 3D), with TP63 transcripts detected in 66.5% of OR-B and 64.2% of OR-D cells within this subcluster, compared to 16.1% and 13.3% of cells outside this subcluster, respectively (Fig 3D). TP63-high cells accounted for 12.0% of OR-B and 7.1% of OR-D cells (Fig 3E) and were largely absent from parental PC9, OR-A, and OR-C cells. These proportions were broadly consistent with the ΔNp63-positive fractions observed by IHC, with both approaches identifying a larger subpopulation in OR-B than in OR-D.

To define the transcriptional features of this subpopulation, we performed differential expression analysis comparing TP63-high and TP63-low cells. In addition to elevated TP63 expression, TP63-high cells exhibited increased expression of the basal-associated keratin KRT6A, CLCA2, the HER3/HER4 ligand NRG1, and genes previously identified in the bulk RNA-seq analysis, including MMP10 and CLEC2B (Fig 3F). Gene set enrichment analysis using Gene Ontology (GO) Biological Process terms revealed enrichment of programs associated with epidermal differentiation, skin development, intermediate filament organization, wound healing, cell junction assembly, and cell-substrate adhesion. In contrast, terms associated with lipid catabolism, glycoprotein biosynthesis, and regulation of inflammatory responses were negatively enriched (Fig 3G; selected terms shown, all adjusted P < 0.05). Together, these findings identify transcriptionally distinct TP63-high and TP63-low subpopulations within the OR-B and OR-D cells, with the TP63-high subpopulation exhibiting features consistent with basal or squamous transdifferentiation.

### SOX2 contributes to early transcriptional adaptation to EGFR inhibition

Our analysis of fully resistant cells identified a distinct basal/squamous-like transcriptional state characterized by elevated TP63 and SOX2 expression and reduced expression of proliferation-associated genes. To identify early adaptive responses to EGFR inhibition that might contribute to the emergence of distinct resistant cell states, we treated PC9 cells with 100 nM gefitinib for 24 h or 7 d and profiled 491 proteins and phosphoproteins by Reverse Phase Protein Array (n=2 replicates per condition). After 24 hours of drug treatment, we observed the expected reduction in EGFR pathway signaling, evidence by reduced phosphorylation of EGFR at Tyr1173. We also observed downregulation of downstream signaling pathways, such as Akt and mTOR signaling, evidenced by reduced levels of phospho-Akt (Ser374) and phospho-S6 protein (Ser235/236) (Fig 4A).

**Figure 4:**
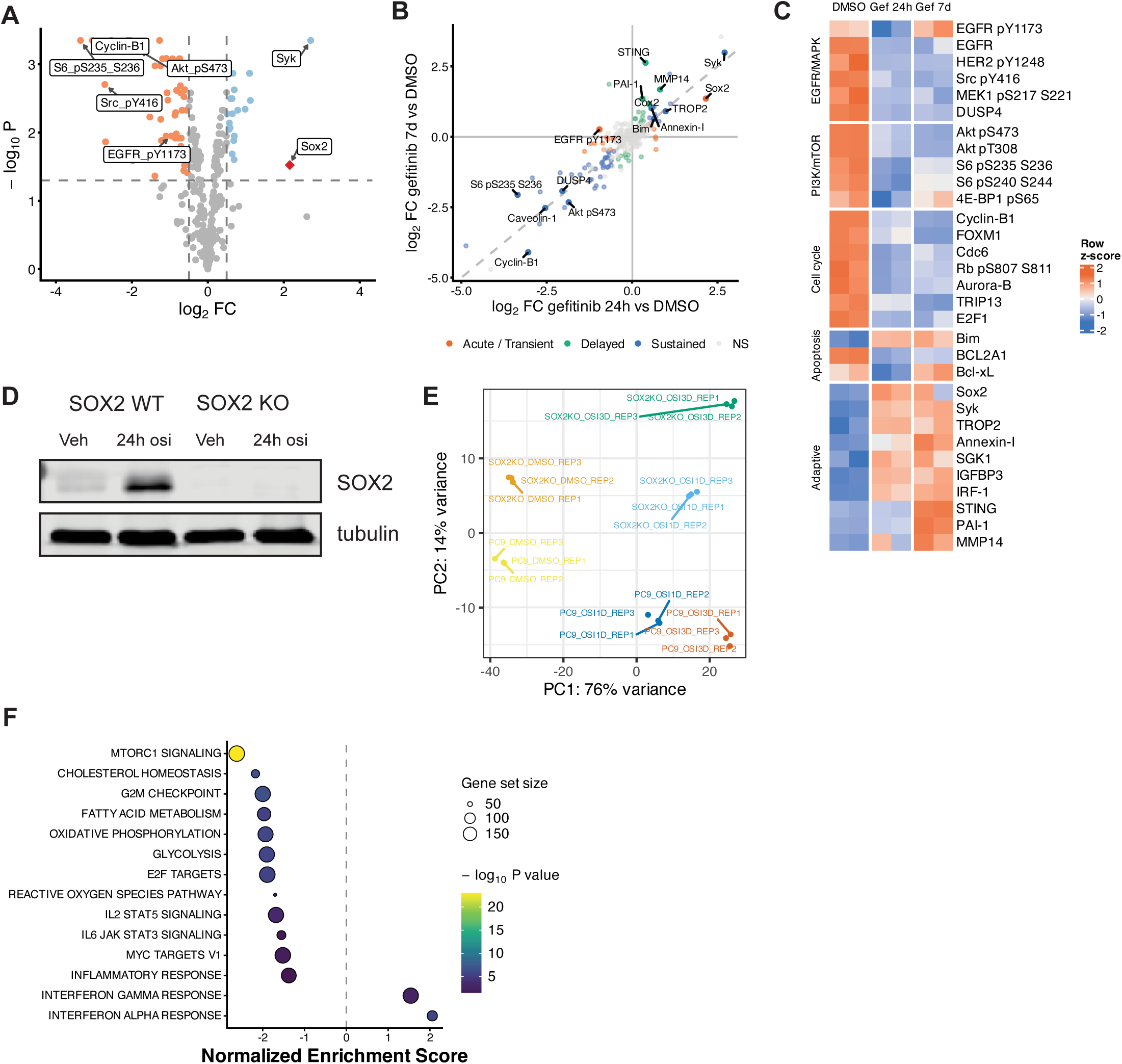
EGFR inhibition suppresses proliferative signaling and transiently induces SOX2 in PC9 cells. **(A)** Reverse-phase protein array (RPPA) analysis of PC9 cells treated with 100 nM gefitinib or DMSO for 24 h (303 antibodies; differential abundance analysis using limma). Dashed lines indicate |log_2_FC| = 0.5 and BH-adjusted P = 0.05. **(B)** Comparison of RPPA log_2_ fold changes following treatment with 100 nM gefitinib for 24 h (x-axis) or 7 d (y-axis), relative to DMSO. Significant changes (BH-adjusted P < 0.05 and |log₂FC| > 0.5) were classified as sustained (both time points, same direction), acute/transient (24 h only), or delayed (7 d only). Dashed line, y = x. **(C)** Heatmap of selected RPPA measurements grouped by biological process or signaling pathway, shown as row z-scores across samples (n = 2 per condition). **(D)** Western blot of SOX2 in SOX2 wild-type (WT) and knockout (KO) cells treated with vehicle or 500 nM osimertinib for 24 h. Tubulin in shown as a loading control. **(E)** Principal component analysis of RNA-seq data from SOX2 WT and KO cells treated with vehicle or 500 nM osimertinib for 1 or 3 d (n = 3 per condition). **(F)** Hallmark gene set enrichment analysis of the SOX2 genotype x treatment interaction following 3d of osimertinib treatment. Positive normalized enrichment scores (NES) indicate a more positive osimertinib response in SOX2 WT than in SOX2 KO cells. Dot size indicates gene set size; color indicates −log_10_ BH-adjusted P.

To characterize the kinetics of the adaptive response, we classified protein changes relative to the DMSO-treated baseline (FDR-adjusted P < 0.05 and |log_2_FC| > 0.5) as sustained (24 h and 7 d), acute (24 h only), or delayed (7 d only) (Fig 4B). EGFR inhibition resulted in sustained suppression of HER2 and PI3K/mTOR signaling, as evidenced by reduced phosphorylation of HER2, Akt, S6, and 4E-BP1 (Fig 4B, 4C). Notably, phospho-EGFR (Tyr1173) returned to baseline by day 7, suggesting partial recovery of EGFR activity despite continued drug treatment (Fig 4C). We also observed sustained suppression of cell cycle-associated proteins, including Cyclin-B1, FOXM1, Cdc6, phospho-Rb (Ser807/811), Aurora B, and E2F1. This was accompanied by a shift in apoptotic protein levels, with sustained induction of the pro-apoptotic factor Bim and downregulation of anti-apoptotic factors BCL2A1 and Bcl-xL (Fig 4C).

Alongside the suppression of EGFR signaling, we observed a broad adaptive response characterized by sustained induction of proteins associated with alternative survival signaling (SGK1, Syk, and IGFBP3) and interferon responses (IRF-1), followed by delayed induction of STING. Proteins associated with epithelial cell identity and matrix remodeling, including TROP2, Annexin-I, and MMP14, were also elevated. Interestingly, SOX2 was strongly induced at 24 h (log2FC = 2.16, FDR-adjusted P = 0.03) but returned to baseline by day 7, distinguishing it as an early, transient response to EGFR inhibition.

Given the role of SOX2 in regulating epithelial cell identity and plasticity, we asked whether its induction contributes to the early transcriptional response to EGFR inhibition. We generated SOX2 knockout (KO) PC9 cells by electroporating Cas9 ribonucleoprotein complexes assembled with two synthetic guide RNAs targeting either end of the SOX2 coding exon. We confirmed loss of SOX2 protein by Western blot in vehicle and osimertinib-treated cells, using 24 hours of osimertinib treatment to induce SOX2 in the wild-type (WT) background (Fig 4D). To define the transcriptional programs that depend on SOX2 during drug treatment, we performed a time-course RNA-seq experiment on SOX2 WT and SOX2 KO cells treated with either vehicle or 500 nM osimertinib for 24 hours or 3 days.

Principal component analysis separated samples by both genotype and treatment condition. Osimertinib treatment was the dominant source of variation, with PC1 (76% of variance) separating vehicle-treated cells from cells treated with osimertinib for 1 day or 3 days. SOX2 loss also altered the transcriptome of PC9 cells independently of treatment, since PC2 (14% of variance) separated SOX2 KO cells from SOX2 WT cells under every condition, including vehicle-treated cells (Fig 4E). This genotype-driven separation along PC2 grew with osimertinib treatment and was largest at day 3, which suggests that SOX2 loss affects both the basal transcriptional state and the adaptive response to EGFR inhibition. Since the baseline differences between SOX2 KO and WT cells would confound a direct comparison of osimertinib-treated samples, we used a DESeq2 model with a genotype-by-treatment interaction term to identify genes whose response to osimertinib depends on SOX2 status, independent of their baseline expression differences.

To identify pathways whose response to sustained EGFR inhibition depends on SOX2, we performed gene set enrichment analysis (GSEA) using the MSigDB Hallmark collection on genes ranked by the day 3 genotype-by-treatment interaction term (Fig 4F). After 3 days of osimertinib treatment, SOX2 KO cells retained higher expression of metabolic and growth-associated programs, including cholesterol homeostasis, fatty acid metabolism, oxidative phosphorylation, and glycolysis, with mTORC1 signaling being the most significantly enriched program in SOX2 KO cells (NES = -2.62). Additionally, SOX2 KO cells were also enriched for proliferative gene signatures (G2M checkpoint, E2F targets, MYC targets v1), suggesting that that SOX2 expression may contribute to the suppression of these programs under EGFR inhibition. Inflammatory signaling programs, including IL2-STAT5, IL6-JAK-STAT3 and the general inflammatory response gene signature were also enriched in SOX2 KO cells. In contrast, interferon-alpha and interferon-gamma response genes were the only Hallmark sets enriched in parental cells, which suggests that SOX2 promotes interferon signaling during osimertinib treatment. Notably, several of the transcriptional programs suppressed in a SOX2-dependent manner during acute osimertinib treatment, including mTORC1 signaling, glycolysis, and cell proliferation-associated programs, were also negatively enriched in the ΔNp63-high osimertinib-resistant lines. Thus, early SOX2-dependent transcriptional adaptation shares features with the basal-like state that emerges during prolonged EGFR inhibition.

## Discussion

Our results describe the genomic and transcriptional changes that accompany acquired therapy resistance in EGFR-mutant lung adenocarcinoma. We maintained four independent PC9 populations in osimertinib for 120 days to derive resistant lines, and all four acquired alterations at RAS-MAPK pathway loci while arriving at distinct cellular states. Two of these lines, OR-B and OR-D, adopted a ΔNp63-high basal-like state, and in both lines this state was confined to a minority of cells rather than being a property of the entire population. In the acute response to EGFR inhibition, we observed transient induction of SOX2 within 24 hours of treatment, which shaped the transcriptional response of drug-tolerant persister cells. Together, these observations indicate that genomic alteration and changes in cell state proceed concurrently under prolonged EGFR inhibition, and that resistant populations remain heterogeneous in cell state even after continuous uniform selection.

The genomic convergence among these populations contrasts with their diverse transcriptional phenotypes. All four resistant lines acquired copy number gains at the *RAF1* locus, and all four acquired an activating lesion in a RAS pathway gene: OR-B and OR-D cells acquired a KRAS p.G12D mutation with concurrent KRAS amplification, while OR-C cells acquired an NRAS p.G12R mutation with NRAS copy number gain, and OR-A cells acquired an NRAS p.E63K mutation. The recurrent acquisition of copy number gains and activating mutations at RAS-MAPK loci under sustained EGFR inhibition is consistent with the bypass mechanisms described in patients progressing on EGFR TKIs^1^. The OR-C cell line was of particular interest in this regard, since it acquired an NRAS activating mutation and copy number gain yet clustered transcriptionally with parental cells, which suggests that resistance in this line proceeded largely through genomic alterations with minimal transcriptional reprogramming. The presence of the KRAS G12D allele in both ΔNp63-high lines illustrates that genetic alterations and transcriptional reprogramming can co-occur during the development of osimertinib resistance. Interestingly, genetic analysis of OR-B and OR-D cells suggested that these two lines arose from a common ancestral subclone. The two lines shared 194 variants with highly correlated allele frequencies, while 82 and 53 variants were unique to OR-B and OR-D cells, respectively. These findings suggest that a pre-existing subclone in the parental population was independently selected in two replicate cultures during prolonged exposure to osimertinib. Paired analyses of adenosquamous tumors and matched pre- and post-transformation specimens have identified no recurrent genomic alterations distinguishing LUAD from LUSC components^2^, and our data are consistent with the ΔNp63-high state arising independently of a specific mutational driver, although a contributory role for the RAS pathway alterations in these lines remains possible. This also implies that whether the ΔNp63-high state arises reproducibly under osimertinib selection or was contingent on the genetic background of this ancestor cannot be resolved with the present panel. Deriving additional resistant lines from clonally isolated parental populations would address this question directly.

The state adopted by OR-B and OR-D cells appears to be basal-like rather than fully squamous. ΔNp63 protein was readily detectable in these lines and nearly all TP63 reads mapped to the ΔNp63a transcript, yet the canonical squamous keratin genes KRT5, KRT6A, and KRT14 were not elevated in bulk RNA-seq, indicating that these calls had not completed a squamous transcriptional program. KRT6A was nonetheless among the genes enriched in the TP63-high subpopulation by single-cell analysis, so its apparent absence in bulk reflects dilution by the ΔNp63-negative majority rather than a genuine failure to induce basal keratins in ΔNp63-high cells. The ΔNp63-high lines also upregulated ALDH1A1 and ALDH3A1, and elevated aldehyde dehydrogenase activity is a known feature of stem-like and therapy-resistant tumor cell populations^9^. A further consideration concerns the enrichment of p53 pathway genes in these lines. PC9 cells carry a TP53 R248Q mutation, and ΔNp63 occupies many of the same response elements as p53, so this enrichment most plausibly reflects ΔNp63 transcriptional activity rather than restored p53 function.

The restriction of the ΔNp63-high state to a subpopulation was established by two independent measurements. ΔNp63 protein was detectable in 19.4% and 10.1% of cells by immunohistochemistry, and TP63-high cells comprised 12.0% and 7.1% of OR-B and OR-D by single-cell RNA-seq. The two approaches agree in magnitude and in their ranking of the lines, indicating that the bulk signal is generated by a minority of cells. This observation is relevant to the molecular characterization of histologic transformation, which has been performed largely on bulk clinical specimens that cannot distinguish a uniformly transformed population from a mixed one. The TP63-high subpopulation formed a distinct transcriptional cluster, with elevated expression of KRT6A, CLCA2, NRG1, MMP10 and CLEC2B and enrichment of programs associated with epidermal differentiation, intermediate filament organization and wound healing, indicating that it constitutes a defined cell state rather than stochastic variation in TP63 expression. Notably, this subpopulation did not expand to dominate either line over 120 days of continuous selection, which suggests the ΔNp63-high state does not confer a cell-autonomous proliferative advantage under drug.

Proliferative programs were negatively enriched in the ΔNp63-high lines relative both to parental cells and to the remaining resistant lines, indicating that reduced expression of cell cycle genes is a feature of this state rather than a general consequence of acquired resistance. The state was also sustained by continued drug exposure. If ΔNp63 expression marked a stably committed lineage, it would be expected to persist after drug removal; instead, following osimertinib withdrawal, ΔNp63 transcript levels declined to 53% and 35% of baseline by day seven in OR-B and OR-D. Two explanations are consistent with these data. ΔNp63-positive cells may revert to a ΔNp63-negative state in the absence of drug, or they may be outcompeted by the ΔNp63-negative cells that constitute the majority of each line, a possibility consistent with the reduced proliferative signature of the ΔNp63-high subpopulation and with its failure to expand under selection. Measurement of proliferation within each subpopulation during withdrawal, or direct tracing of labeled ΔNp63-positive cells, would distinguish between them and establish whether the state is reversible.

Our analysis of the acute drug response identifies SOX2 as an early and transient component of adaptation to EGFR inhibition. SOX2 was among the most strongly induced proteins at 24 hours and had returned to baseline by seven days, distinguishing it from the sustained signaling and apoptotic changes that dominated the proteomic response. Using a genotype-by-treatment interaction model, we found that SOX2 knockout cells retained higher expression of mTORC1 signaling, oxidative phosphorylation, glycolysis and proliferative programs after three days of drug treatment, indicating that SOX2 contributes to the suppression of growth and metabolic activity that characterizes drug-tolerant cells. Interferon response programs were the only gene sets enriched in SOX2 wild-type cells, suggesting that SOX2 also promotes interferon signaling during drug treatment. TP63 has been reported to suppress interferon-γ signaling in squamous carcinomas^10^, raising the possibility that the two lineage factors exert opposing effects on this pathway at different stages of resistance.

Although SOX2 induction was transient in parental cells following EGFR inhibition, elevated SOX2 expression was observed in both ΔNp63-expressing resistant lines. This is intriguing given the established cooperation between SOX2 and p63 in driving squamous carcinomas^3^. However, SOX2 expression was not restricted to the TP63-high subpopulation within these lines. Although both the acute SOX2-dependent response and the ΔNp63-high state are associated with reduced proliferation, whether they are developmentally linked or represent distinct adaptations to EGFR inhibition remains unclear. Lineage tracing of cells that induce SOX2 early during treatment could help distinguish these possibilities.

We note that our study is limited to a single EGFR-mutant cellular background, and profiling of resistant populations under continuous drug treatment may capture transcriptional responses to ongoing EGFR inhibition as well as more stable features of resistance. Extending these studies to additional EGFR-mutant backgrounds and in vivo models will be important for establishing the generality of our findings.

In summary, independently evolved osimertinib-resistant populations converge on alterations at RAS–MAPK pathway loci while diverging transcriptionally, and one of the resulting states, a ΔNp63-high basal-like state, occupies only a minority of cells and depends in part on continued drug exposure. We further identify SOX2 as a transient early regulator of the drug-tolerant transcriptional response. The coexistence of RAS–MAPK pathway alterations and distinct transcriptional states suggests that targeting the genetic drivers of resistance may be necessary but insufficient to fully eradicate resistant populations. Moreover, the transient induction of SOX2 raises the possibility that early adaptive responses represent therapeutic vulnerabilities that are no longer apparent once resistance is established.

## Materials and Methods

### Cell lines and culture

PC9 cells were obtained from Sigma-Aldrich and cultured in RPMI-1640 (Gibco, 22400089) supplemented with 10% Fetal Bovine Serum, 1% L-glutamine (Gibco, 25030081), and 1% penicillin-streptomycin (Gibco, 15140122) at 37°C with 5% CO_2_. PC9-NT cells, which stably express SpCas9 and TagRFP together with a non-targeting control sgRNA, were derived as described previously^11^. Osimertinib (SelleckChem, S7297) was dissolved in DMSO at 0.5 mM, stored at -80°C, and diluted in culture medium to a final concentration of 0.5 µM; vehicle controls received an equivalent volume of DMSO.

### Evolved resistance assay

Four replicate populations were evolved in parallel from PC9-NT cells. Each replicate was seeded at 1x10^6^ cells in 10 cm plates and maintained continuously in medium containing 500 nM osimertinib, replaced every 2 days. Every 7 days, cells were detached using 0.25% trypsin-EDTA (Gibco, 25200056), counted on a Bio-Rad TC20 Automated Cell Counter, and replated in full when the viable count was below 1x10^6^, or at 1x10^6^ cells when it exceeded this threshold. Passaging continued for 120 days, after which the four surviving populations were expanded and designated OR-A, OR-B, OR-C, and OR-D. Treatment-naïve PC9 and PC9-NT populations were maintained in parallel in vehicle-containing medium over the same interval.

### CRISPR knockout by RNP electroporation

CRISPR-Cas9 knockout of SOX2 was performed by ribonucleoprotein (RNP) delivery of Cas9 and synthetic guide RNA. Two Alt-R synthetic sgRNAs targeting SOX2 (Integrated DNA Technologies) were resuspended in 10mM Tris pH 8.0 and complexed with Alt-R S.p. Cas9 V3 protein (Integrated DNA Technologies, 1081058) at an approximately 1:1 molar ratio for 20 min at room temperature. RNP complexes were electroporated into 1x10^6^ PC9 cells per reaction on a Lonza Nucleofector 2b device in Solution V (Lonza) using program D-023, according to the manufacturer’s instructions. Parallel reactions with a non-targeting Alt-R control sgRNA was also performed. Cells were returned to complete medium and allowed to recover for 72 h. Cells were expanded as polyclonal populations and loss of SOX2 protein was confirmed by Western blot.

### Whole-exome sequencing

Genomic DNA was isolated from cells using the DNeasy Blood and Tissue Kit (Qiagen, 69506) according to the manufacturer’s instructions and quantified by Nanodrop. Purified genomic DNA from the four resistant populations (OR-A to OR-D) and the parental PC9 population was submitted to Azenta Life Sciences (GENEWIZ) for whole-exome capture with the Twist Comprehensive Exome kit (Twist Bioscience) and sequencing on an Illumina NovaSeq X Plus, generating 2x150bp paired-end reads at a target output of approximately 20 Gb per sample. At least 85% of bases met the Q30 in the vendor quality report.

### Exome data processing, variant and copy-number calling

Exome reads were processed with nf-core/sarek v3.9.0, executed using Nextflow v25.10.1 with Apptainer containers. Reads were aligned against the GATK GRCh38 reference bundle in exome mode, using pipeline defaults for alignment, duplicate marking, and base-quality-score recalibration. Median coverage across capture targets ranged from 119X to 166X, with at least 99% of target bases covered at 30X or greater, quantified using mosdepth 0.3.10.

Variants were called with Mutect2 (GATK v4.6.1.0), specifying each resistant population as the tumor sample and PC9-NT as its matched normal, and calling the four pairs jointly to yield a single multi-sample call set. Thus, sequence variants reflect those acquired during resistance evolution rather than somatic variants relative to a germline reference. Calls were filtered with FilterMutectCalls using the contamination and read-orientation models generated by the pipeline; no panel of normals was used. Variants were annotated with Ensembl VEP 115.2 and snpEff v5.4c.

Copy number profiles were inferred from WES data using CNVkit v0.9.10 within nf-core/sarek, using Twist Comprehensive Exome target regions as capture targets. Since parental PC9 cells are aneuploid, all lines were analyzed in tumor-only mode against a flat copy-neutral reference, using hybrid-capture mode with low-coverage bins excluded. Segmentation was performed by circular binary segmentation. Copy-number alterations acquired in resistant lines were defined as regions where the segment log2 ratio differed from PC9 by greater than 0.3 across at least 50 target bins. Allele-specific copy number was estimated with cnvkit.py call using B-allele frequencies at PC9-heterozygous SNPs genotyped with bcftools v1.18. Copy-number profiles were plotted in R using ggplot2; acquired events smaller than 2 Mb are not shown.

### Bulk RNA sequencing

Total RNA was extracted from cells with the RNeasy Mini Kit (Qiagen, 74106) following the manufacturer’s instructions, including on-column DNase treatment, and quantified by Nanodrop. RNA integrity numbers were 4.4-9.6 as measured by Agilent Bioanalyzer. Two independent biological replicates were collected per population for PC9, PC9-NT, and OR-A through OR-D (12 libraries total). Library preparation was performed by Novogene using poly-A enrichment and sequenced on an Illumina NovaSeq X Plus instrument with 2x150bp paired-end reads at a target output of 6 Gb of raw data per sample.

### Bulk RNA sequencing analysis

Sequencing reads were processed with nf-core/rnaseq v3.20.0, executed using Nextflow v25.04.2 with Apptainer containers, against the hg38 assembly with GENCODE release 43 annotation. Adapters and low-quality bases were trimmed with Trim Galore 0.6.10. Transcript abundances were estimated with salmon 1.10.3, and estimates were summarized to the gene level with tximeta 1.20.1. Library quality was assessed with FastQC 0.12.1, RSeQC 5.0.1, Qualimap 2.3 and dupRadar 1.32.0, and summarized with MultiQC.

Gene-level counts were restricted to protein-coding genes according to biotype annotations from Ensembl release 109. Differential expression analysis was performed in DESeq2 v1.50.2 with samples assigned to one of three levels: high (OR-B, OR-D), low (OR-A, OR-C), and parental (PC9, PC9-NT). Each level therefore comprises two independently derived populations, each sequenced in duplicate. Log2 fold changes for each contrast were extracted from the fitted model and genes with a |log_2_FC| > 1 and Benjamini-Hochberg (BH) adjusted p-value < 0.05 were considered differentially expressed.

Gene set enrichment analysis was performed with fgsea v1.36.2 on genes ranked by the Wald test statistic, against the MSigDB Hallmark gene set collection retrieved using msigdbr v26.1.1. Gene sets containing between 15 and 500 genes were tested, and those with a BH-adjusted p-value below 0.05 were considered enriched. Analyses were performed in R v4.5.3.

Sequencing reads from the SOX2 knockout experiment were processed identically. Gene-level counts were restricted to protein-coding genes and analyzed in DESeq2, modeling SOX2 genotype (WT or KO), treatment (vehicle, 24 h osimertinib, or 3 d osimertinib), and their interaction (n = 3 replicates per condition). Because SOX2 loss altered the transcriptome of untreated cells, genes whose response to osimertinib depended on SOX2 status were identified from the genotype-by-treatment interaction, which estimates the difference in drug response between genotypes independent of their baseline difference, rather than by direct comparison of drug-treated samples. Gene set enrichment analysis was performed with fgsea on genes ranked by the Wald statistic of the day 3 interaction term, against the MSigDB Hallmark collection, using the same gene set size and significance thresholds described above.

### Single-cell RNA sequencing

The four resistant populations and the parental PC9 population were harvested at 70% confluency using 0.05% trypsin-EDTA (Gibco), washed in 1X PBS + 0.04% BSA, and assessed for viability by Countess 2FL and trypan blue staining; suspensions exceeding 90% viability were submitted to the Genomics and Bioinformatics Shared Resource at Fred Hutchinson Cancer Center, who performed library preparation and sequencing. Libraries were generated with the Chromium Single Cell 3’ Gene Expression v4 GEM-X kit (10X Genomics) at a target recovery of 10,000 cells per sample and sequenced on an Illumina NovaSeq X+ flow cell with a 28 + 90 bp paired-end read configuration.

Reads were aligned and counted with Cell Ranger v10.1.0 against the GRCh38-2024-A reference transcriptome with intronic reads included. Libraries were sequenced to a depth of 190-273 million read pairs, yielding 3,745-8,660 cells per sample at 29,138-59,382 mean reads per cell and 4,860-7,196 median genes per cell.

### Single-cell RNA sequencing analysis

Filtered feature-barcode matrices from the five libraries were concatenated in scanpy v1.12 (anndata 0.2.10, Python 3.12.12), yielding 29,972 barcodes across 38,606 genes. Quality-control thresholds were applied per library: barcodes were flagged when the log-transformed library size, number of detected genes, or fraction of counts in the top 20 genes deviated by more than five median absolute deviations from the library median in either direction, or when the fraction of mitochondrial counts exceeded three median absolute deviations above the library median. Flagged barcodes were discarded along with cells expressing fewer than 200 genes, and genes detected in fewer than three cells were also removed, leaving 27,675 cells. Doublets were scored per library with scrublet as implemented in scanpy, but no barcode was excluded on this basis.

Counts were normalized to 10,000 per cell and log-transformed. The 2000 most variable genes were selected by the Seurat dispersion-based method with library of origin as the batch key. Total counts and mitochondrial fraction were regressed out of the count matrix and values were scaled to unit variance and clipped at 10. Principal components were computed on the scale matrix, a nearest-neighbor graph was constructed from the first 50 principal components using 15 neighbors, and cells were embedded by UMAP. Leiden clustering was performed at 0.3 resolution, resolving 6 clusters.

Pseudobulk profiles were generated from the OR-B and OR-D libraries to compare the TP63-high subpopulation with the remainder of those lines. Cells assigned to Leiden clusters 2, 4, and 5 were retained; cluster 5 was designated TP63-high and the other two TP63-low. Raw counts were restored from the original matrix and restricted to protein-coding genes defined by the GENCODE annotation distributed with the Cell Ranger GRCh38-2024-A reference. Raw counts were summed within each library and TP63 status with decoupler v2.2.0, and profiles comprising fewer than 10 cells or fewer than 1000 total counts were discarded. Differential expression was assessed with PyDESeq2 v0.5.4, modelling cell line of origin and TP63 status as a blocking factor, with Cook’s distance refitting enabled.

### Reverse-phase protein array

Two replicate populations per treatment were seeded at 1x10^6^ cells in 10 cm plates and treated with DMSO or 100 nM gefitinib (SelleckChem, S1025) for 24 h or 7 d. Cell pellets were harvested at 70% confluency, washed in 1X PBS (Gibco), and submitted to the Functional Proteomics RPPA Core Facility at the University of Texas MD Anderson Cancer Center, who performed protein extraction, serial dilution, array printing, antibody incubation and signal quantification according to established protocols. 6 samples were submitted, comprising 3 groups and 2 replicates per group.

Normalized L4 log2 values for 491 antibodies were returned by the facility, which were restricted to antibodies designated as validated, leaving 301 validated antibodies. Differential abundance was calculated using limma v3.66.0 and residual variances were moderated by empirical Bayes shrinkage. Antibodies with a BH-adjusted p-value below 0.05 were considered differentially abundant.

## ACKNOWLEDGEMENTS

We thank members of the Alvarez Lab for their thoughtful feedback at all stages of this study, and Dr. Wei Sun for helpful discussions on statistical inference. This work was funded by the National Cancer Institute under award R01CA285322 (to J.V.A.), startup funds from the Fred Hutchinson Cancer Center (to J.V.A.), and by the Kuni Foundation. This research was supported by the following shared resources of the Fred Hutch/University of Washington/Seattle Children’s Cancer Consortium (P30 CA015704): Genomics & Bioinformatics Shared Resource, RRID:SCR_022606.

## Notes

### Competing Interest Statement

The authors have declared no competing interest.

